# Mitigating Mustard Vesicant-Induced Corneal Injury via Topical Oxygen Emulsion: Targeting Hypoxia, Mitochondrial Dysfunction and Inflammation

**DOI:** 10.64898/2026.11.27.768408

**Authors:** Asmaa A. Zidan, Zhirong Lin, Sheyda Najafi, Hennaav K. Dhillon, Yi Li, Jia Yin

## Abstract

**Purpose:** Mustard vesicants, sulfur and nitrogen mustard (NM) are chemical weapons that can cause blindness without effective treatment. This study characterizes NM-induced ocular changes, investigates metabolic and mitochondrial dysfunction, and explores hypoxia-inducible factor (HIF) signaling in a murine NM keratopathy model. Additionally, it evaluates the therapeutic potential of topical supersaturated oxygen emulsion (SSOE) in mitigating this injury.

**Methods:** A murine model of NM keratopathy was developed via the topical application of NM (3 µL of 5 mg/mL) to the cornea for 5 minutes, and disease progression was evaluated using slit-lamp biomicroscopy, OCT, corneal fluorescein staining, and histopathology. Molecular and cellular responses were assessed using RT-PCR, flow cytometry, and immunofluorescence. In *vitro* studies in corneal epithelial cells (CECs) assessed NM-induced oxidative stress, mitochondrial dysfunction, and hypoxia signaling. SSOE was administered topically post-exposure daily for 14 days, and its therapeutic impact was evaluated on structural integrity, inflammation, angiogenesis, hypoxia, and fibrosis.

**Results:** NM exposure caused corneal neovascularization, epithelial injury, stromal edema, and endothelial cell loss, with significant corneal thickening sustained up to 28 days post-exposure. Flow cytometry revealed early and persistent immune cell infiltration, along with elevated expression of NF-κB, TNF-α, and IL-1β. Oxidative stress markers (H₂O₂) and mitochondrial stress indicators (DRP1, BNIP3) were significantly increased in the aqueous humor and cornea. Metabolic assays showed elevated MitoSOX, nitrotyrosine, and ROS levels, reduced intracellular pH, enhanced glycolysis, and impaired mitochondrial respiration with decreased ATP production in CECs *in vitro*. NM-induced HIF-1α expression and vascular endothelial growth factor (VEGF) upregulation in CECs, vascular endothelial cells, and fibroblasts *in vitro* and in the cornea and iris up to day 14 post-exposure in *vivo*. Pimonidazole staining confirmed ocular hypoxia. Topical SSOE significantly reduced corneal neovascularization, hyphema, and edema, preserved corneal structure, and decreased VEGF-A and TNF-α levels in the cornea and iris. Flow cytometry confirmed reductions in immune cell infiltration, cellular hypoxia, and cell death with SSOE treatment.

**Conclusion:** NM induces progressive ocular pathology driven by inflammation, oxidative stress, metabolic dysfunction, and hypoxia-mediated neovascularization. Topical SSOE effectively reverses NM-induced hypoxia, suppresses inflammatory and angiogenic signaling, and preserves corneal structure and function. These findings highlight the therapeutic potential of oxygen-based interventions as topical medical countermeasures against mustard vesicant injury.

## Introduction

Mustard agents, including sulfur mustard and nitrogen mustards, are potent chemical warfare agents known for their vesicant properties ^1^. Ocular exposure to these agents can result in a spectrum of injuries, ranging from conjunctivitis and corneal epithelial damage to corneal edema, ulceration, and, in severe cases, perforation, potentially leading to permanent vision loss ^2,3^. Notably, some individuals develop delayed keratitis years after the initial exposure, further complicating long-term outcomes ^3,4^. Despite the severe ocular consequences associated with mustard agents, the underlying pathogenic mechanisms remain poorly understood ^5^.

Mustard agents are highly lipophilic, allowing them to rapidly penetrate mucous membranes and cellular membranes ^6^. Acting as alkylating agents, they induce widespread cellular damage by targeting DNA, proteins, and lipids ^7^. Among their cytotoxic effects, mustard agents are known to disrupt mitochondrial function, leading to cellular dysfunction, apoptosis, and tissue injury ^8^. Studies have demonstrated that sulfur mustard exposure induces mitochondrial dysfunction within hours, contributing to cell apoptosis ^9^. Similarly, nitrogen mustards promote mitochondrial dysfunction and oxidative stress, characterized by decreased mitochondrial protein content and increased reactive oxygen species (ROS) production, ultimately exacerbating cellular damage ^10^. The oxidative stress resulting from mitochondrial dysfunction is a key factor in mustard agent-induced toxicity, triggering DNA damage, lipid peroxidation, and activation of cell death pathways^7^.

Hypoxia-inducible factor 1-alpha (HIF-1α) plays a crucial role in regulating mitochondrial function under hypoxic conditions ^11,12^. While HIF-1α activation can initiate protective mechanisms—such as reducing mitochondrial mass and metabolism to decrease ROS production—it can also contribute to mitochondrial dysfunction^13–15^. Specifically, HIF-1α has been shown to promote mitochondrial dysfunction through dynamin-related protein 1 (Drp1)-dependent mitochondrial fission, altering mitochondrial dynamics and metabolic function ^16,17^. Additionally, HIF-1α can drive mitochondrial autophagy by upregulating BNIP3, further influencing mitochondrial turnover ^18^. However, the interplay between HIF-1α and mitochondrial function in nitrogen mustard (NM)-induced ocular injury remains unexplored.

Previous studies have demonstrated the involvement of HIF signaling in ocular injury and highlighted the therapeutic potential of oxygen supplementation in alleviating chemical and mechanical damage ^19–22^. However, the specific role of HIF signaling in NM-induced ocular injury remains unclear. We previously developed a supersaturated oxygen emulsion (SSOE) that delivers high levels of oxygen to the eye and has been shown to reverse ocular tissue hypoxia following chemical injury ^19^. In this study, we investigate the impact of NM exposure on corneal cell metabolism and mitochondrial function and examine the role of HIF-1α in mediating these metabolic changes both *in vitro* and *in vivo*. Additionally, we established an NM-induced ocular surface injury model that closely mimics human pathology and evaluated the therapeutic potential of HIF inhibition via SSOE in mitigating NM-induced ocular damage

## Methodology

### Animal

This study adhered to the ARVO Statement for the Use of Animals in Ophthalmic and Vision Research and received approval from the institutional animal care and use committee. Adult BALB/c mice (both males and females), aged 8 to 10 weeks, were housed in pathogen-free conditions with controlled temperature and humidity, following a 12-hour light-dark cycle. General anesthesia was induced via intraperitoneal injection of ketamine (60 mg/kg) and xylazine (6 mg/kg), while local anesthesia was administered with a single drop of 0.5% proparacaine hydrochloride (Bausch & Lomb, Tampa, FL, USA).

### NM Ocular Surface Injury

NM ocular surface injury was induced by topical application of 3μl of 25mM NM solution (Mechlorethamine hydrochloride, Sigma Aldrich, USA) on the ocular surface for five minutes. Excess NM was blotted off with sterile paper. After the injury, mice were placed on a heating pad. Upon recovery, mice received analgesia (0.05 mg/kg Ethiqa XR) via subcutaneous injection, and triple antibiotic eye ointment was applied to prevent infection.

### Anterior Chamber Oxygen Concentration Measurement

Oxygen levels in the anterior chamber were assessed using the DP-PSt7-2 oxygen sensor (PreSens, Regensburg, Germany). Following NM exposure, a 28-gauge needle was used to create a narrow, self-sealing tunnel in the temporal cornea near the limbus. Measurements were taken immediately and continued for up to one hour.

### Topical SSOE treatment

A 25% SSOE emulsion was formulated to deliver high oxygen concentrations, using perfluorodecalin (Mel-Co®, USA), Phospholipon 90H (American Lecithin Co., USA), and Polawax (Croda Inc., USA), as previously described ^19^. Emulsions were prepared sterilely, with optimized oxygenation levels. After an injury, 50 µL of SSOE was applied to the ocular surface for 10 minutes, followed by daily 5-minute treatments as topical eye drops for 14 days.

### Clinical Evaluation

Mice’s eyes were examined using slit-lamp microscopy (Topcon, Tokyo, Japan). Corneal neovascularization was graded on a 0-12 scale based on vessel length and density, with 0 indicating no vessels and 3 representing complete vascularization in each of the four regions ^23^. Corneal epithelial damage was assessed via fluorescein staining, where 1 μL of 2% fluorescein was applied to the conjunctival sac, followed by a PBS wash. Epithelial punctate staining was scored using the NEI system (0-15). Anterior segment (AS) structural changes were evaluated with AS-OCT imaging (Bioptigen Spectral Domain Ophthalmic Imaging System). In vivo, confocal microscopy (IVCM) was performed to assess corneal ultrastructural changes.

### Cell Culture

Telomerase-immortalized human corneal epithelial cells (hCECs), kindly provided by Dr. Pablo Argüeso, were maintained in 12-well plates using keratinocyte serum-free medium supplemented with 5 ng/mL epidermal growth factor and 50 μg/mL bovine pituitary extract (Life Technologies Inc., New York, NY). Cells were incubated at 37°C with 5.0% CO₂, with media changes the following day and then every other day until experimentation. The murine corneal fibroblast cell line (MK/T1) and vascular endothelial cell line (VEC) were cultured in Dulbecco’s Modified Eagle Medium (DMEM; Thermo Fisher Scientific Inc., Grand Island, NY) supplemented with 10% fetal bovine serum (FBS). The human corneal endothelial cell line (hCEnC-21T), generously provided by Dr. Ula Jurkunas (Schepens Eye Research Institute), was maintained in a supplemented Chen medium (OptiMEM-I, Invitrogen).

### Mitochondrial Stress Test

The mitochondrial stress test was performed using Seahorse XF Cell Mito Stress Test Kit (Agilent, USA) according to the manufacturer protocol ^24^. Baseline measurements were recorded before the sequential addition of test compounds. Oxygen consumption rate (OCR) was then assessed following injections of 1.5µM oligomycin, 2.0µM carbonyl cyanide 4-(trifluoromethoxy) phenylhydrazone (FCCP), and 0.5µM Rotenone and Antimycin A (RAA). Each stage (baseline, oligomycin, FCCP, and RAA) was measured in triplicate to ensure accuracy. Each measurement cycle included a 3-minute mixing phase followed by a 3-minute reading period. Mitochondrial respiration parameters were analyzed using Agilent Seahorse Wave Pro software. Following completion of the assay, cells were placed on ice, washed twice with PBS, and lysed using RIPA buffer (50 μL/well). Protein concentration in each well was determined using a BCA assay kit (Thermo Fisher, USA), with bovine serum albumin as the standard. The total protein content (mg) per well was used to normalize the OCR.

### Glycolytic Stress Test

To assess the glycolytic function of CECs following NM treatment, cells were seeded at 20,000 per well in a 96-well plate and treated with 10 μM or 100 μM NM for 24 hours. The glycolytic stress test was performed using the Seahorse XF Glycolysis Stress Test Kit (Agilent, USA) to measure key parameters of glycolytic activity via extracellular acidification rate (ECAR). Cells were treated with glucose, oligomycin, and 2-deoxyglucose (2-DG) to evaluate basal glycolysis, glycolytic capacity, and reserve ^25^. Protein concentration in each well was quantified using a BCA assay kit, with bovine serum albumin as the standard. The total protein content (mg) per well was used to normalize the ECAR.

### Intracellular ROS Production Assay *in vitro*

Corneal epithelial cells were cultured at a density of 20,000 cells per well in a 96-well plate for 24 hours, followed by treatment with either 10 µM or 100 µM NM for 24 hours. The next day, intracellular ROS levels were assessed using Abcam’s Cellular ROS Detection Assay Kit (Cellular ROS Assay Kit, Abcam, USA) according to the manufacturer’s protocol. The ROS Deep Red Dye Working Solution was prepared as per kit instructions and added to the cells, which were then incubated for 30 to 60 minutes at 37°C, and protected from light. After incubation, the dye solution was removed, and the cells were washed with the provided buffer to eliminate excess dye. Fluorescence was measured using fluorescence microscopy, flow cytometry, or microplate fluorometry, with excitation/emission wavelengths of 650/675 nm.

### Assessment of intracellular pH *in vitro*

Corneal epithelial cells (20,000 cells per well) were seeded in a 96-well plate and treated with either 10 µM or 100 µM NM for 6 hours. Cellular pH was measured using the Intracellular pH Assay Kit (Abcam, USA) according to the manufacturer’s instructions. The kit utilizes a fluorescent probe, where low fluorescence indicates a low pH (acidic conditions). After treatment, the cells were analyzed to assess intracellular pH levels based on the fluorescence signal.

### MitoSOX Assay

CEC were cultured at a density of 100,000 cells per coverslip and subjected to NM treatment for 24 hours. Post-treatment, cells were incubated with 10 µM MitoSOX™ Red reagent (Thermo Fisher, USA) in Hank’s Balanced Salt Solution (HBSS) containing calcium and magnesium for 10 minutes at 37°C, protected from light. Following incubation, cells were gently washed three times with warm HBSS to remove excess dye. The stained cells were then imaged using confocal microscopy, to detect mitochondrial superoxide production.

### Immunocytochemistry of hCEC

CEC were seeded onto 12 mm coverslips at a density of 10 × 10³ cells/cm² and treated with increasing concentrations of NM for 24 hours. Following incubation, cells were fixed with 4% paraformaldehyde for 10 minutes, washed with PBS, and permeabilized using PBS containing a low-concentration detergent for 15 minutes. The cells were then blocked in 5% bovine serum albumin for 30 minutes before being incubated overnight with a nitrotyrosine primary antibody (Thermo Fisher, USA). After washing, cells were treated with a secondary antibody, mounted using a Vectashield mounting medium containing DAPI, and examined under a confocal microscope.

### Flow Cytometry Analysis

Cornea and iris tissues were harvested on days 1 and 14 and enzymatically digested into single-cell suspensions. CECs, VECs, fibroblasts, and CEnCs were trypsinized to generate single-cell suspensions 24 hours after NM exposure *in vitro*. The cells were stained with antibodies targeting HIF-1α-APC (BioLegend, USA), CD45-Pacific Blue, and VEGF-FITC (BioLegend, USA). Propidium iodide was used to assess cell viability. Flow cytometry was performed to quantify marker expression, and data were presented as percentages of positive cells. Gating strategies followed established protocols to ensure reproducibility.

### ROS Production Assay in Aqueous Humor

The H₂O₂ levels in the mouse aqueous humor (3 µL), collected from the dilated mouse anterior chamber using 27-gauge needles, were measured using the Amplex Red Hydrogen Peroxide Assay Kit (Molecular Probes, OR) following the manufacturer’s protocol. Fluorescence was quantified using a microplate reader (SpectraMax Plus384, Molecular Devices). TNF-α concentration was measured in AH using a TNF-α ELISA kit (R&D Systems, MN) according to the manufacturer’s instructions.

### Detection of tissue hypoxia using Hypoxyprobe™

Tissue hypoxia was detected using Hypoxyprobe™ (pimonidazole hydrochloride, Hypoxyprobe, Inc., MA, USA). Pimonidazole was dissolved in 0.9% normal saline and administered intraperitoneally at a dose of 60 mg/kg body weight to mice 1 and 24 hours after NM exposure. Forty minutes post-injection, mice were euthanized, and their eyes were enucleated and embedded in paraffin for subsequent sectioning.

### Histology and Immunohistochemistry

Histological examination was conducted at the end of the experiments. The eyes were harvested, fixed in formalin, and embedded in paraffin, then sectioned and stained with hematoxylin and eosin (H&E) or Alcian blue-PAS for examination under bright-field microscopy. For immunohistochemistry, the sections were de-paraffinized and blocked with 2% BSA and 0.1% Triton X-100 for 1 hour at room temperature. The slides were then incubated overnight at 4°C with CD45 or α-SMA antibodies (Abcam, USA). After washing with PBST, the slides were incubated with appropriate fluorescently labelled secondary antibodies diluted in 1% BSA, washed three times, and mounted with Vectashield containing DAPI.

Corneal neovascularization and endothelial integrity were assessed using whole mounts with CD31 and zonula occludens-1 (ZO-1) staining. After incubation with primary antibodies, the secondary antibody was applied, followed by washes and mounting for analysis. All the slides were visualized using a confocal laser scanning microscope (SP8, Leica, Wetzlar, Germany)

### Real-Time PCR

Total RNA was isolated from mouse corneal or iris tissues using the RNeasy® Micro Kit (Qiagen, Valencia, CA, USA), and complementary DNA (cDNA) was synthesized using the SuperScript™ III Kit (Thermo Fisher Scientific Inc., Grand Island, NY) according to the manufacturer’s instructions. Quantitative real-time PCR (RT-PCR) was performed on the LightCycler® 480 II System (Roche Applied Science GmbH, Germany). All experiments were conducted in duplicate, with gene expression levels normalized to the housekeeping gene glyceraldehyde 3-phosphate dehydrogenase (GAPDH) mRNA.

### Statistical Analysis

Statistical analyses were conducted using GraphPad Prism software (version 10). All data are presented as mean±SEM. One-way ANOVA with Tukey’s post hoc tests was applied for multiple comparisons, and an unpaired t-test was applied to the two groups’ comparison. P-values <0.05 were considered statistically significant.

## Results

### NM Exposure Induces Oxidative and Metabolic Stress in CECs

To investigate the cellular mechanisms underlying NM-induced injury, we examined oxidative stress, metabolic dysregulation, and cell viability in CECs *in vitro*. Immunostaining revealed a dose-dependent increase in nitro-tyrosine expression, a marker of oxidative stress, in NM-treated CECs (**Figure 1A**). Consistently, NM exposure significantly elevated intracellular reactive oxygen species (ROS) levels (*P* < 0.05) (**Figure 1B**), indicating heightened oxidative stress.

**Figure 1.**
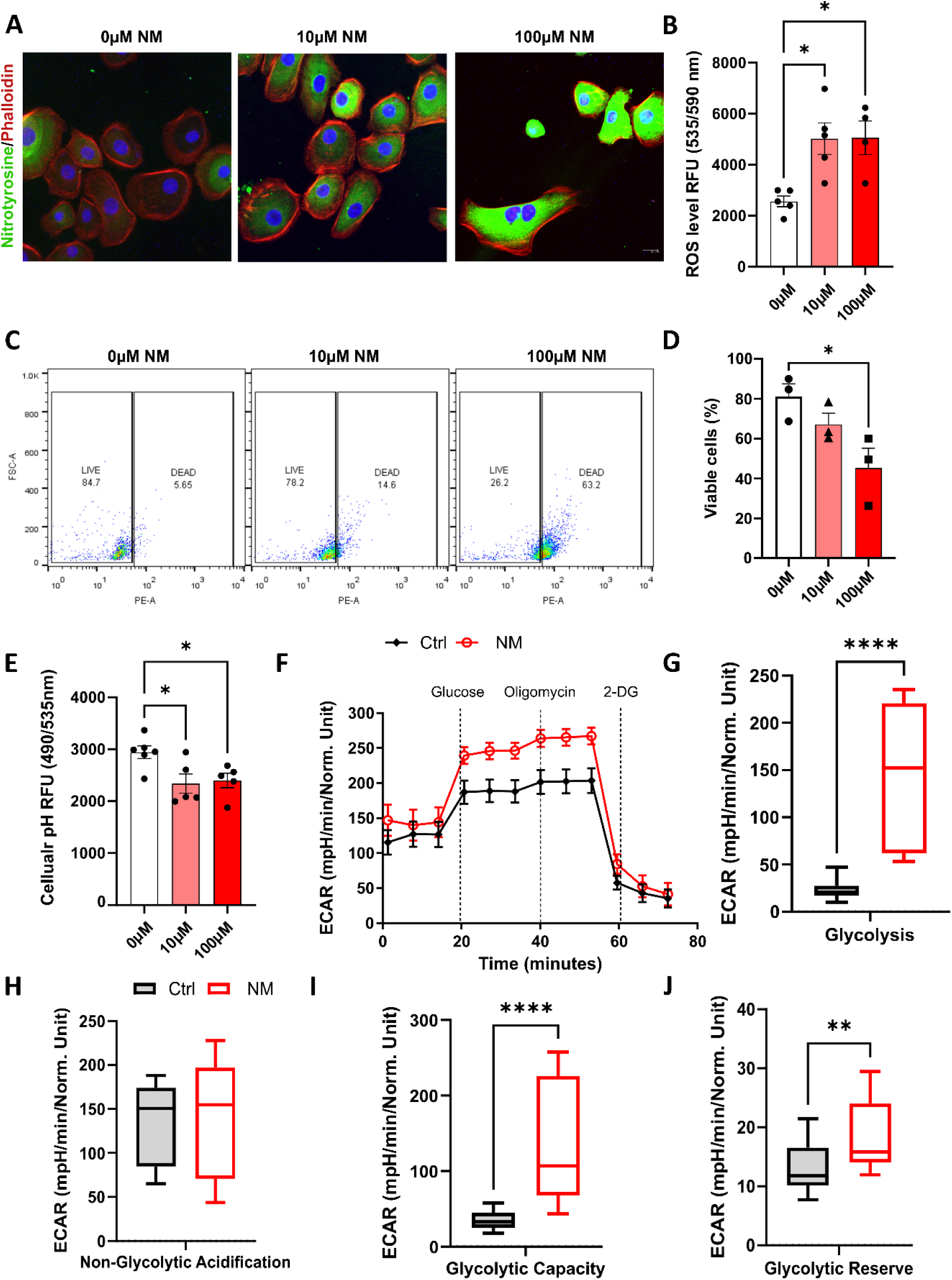
NM Induces Oxidative and Glycolytic Stress in Corneal Epithelial Cells (CECs) *in vitro*. Corneal epithelial cells (CECs) were exposed to increasing concentrations of NM, and oxidative stress, metabolic changes, and cell viability were assessed. (**A**) NM exposure led to a dose-dependent increase in nitrotyrosine expression (an oxidative stress marker, green). Phalloidin staining (red) highlights cell morphology (Scale bar = 20 µm). (**B**) NM exposure significantly increased intracellular reactive oxygen species (ROS) levels in CECs (n = 3/group). (**C, D**) Flow cytometry analysis shows reduced CEC viability in response to NM exposure, assessed by propidium iodide staining (n = 3/group). (**E**) NM exposure induced cellular acidosis, as indicated by a decrease in intracellular pH (n= 5/group). (**F**) Seahorse metabolic analysis revealed an increased extracellular acidification rate (ECAR), indicating glycolytic activation in CECs treated with 10µM NM for 24 hours. (**G**) NM exposure significantly increased the glycolytic rate. (**H**) No significant changes were observed in nonglycolytic acidification following NM exposure. (**I, J**) NM exposure led to a significant increase in glycolytic capacity and glycolytic reserve. (N = 20/group). P values were calculated using one-way ANOVA (**B, C, E**) and an unpaired t-test (**G–J**). Data are presented as mean ± SEM. \**P* < 0.05, \*\**P* < 0.01, \*\*\*\**P* < 0.0001.

Given this oxidative burden, we next assessed the impact of NM on cell viability using flow cytometry with PI staining. NM exposure led to a substantial reduction in cell viability, with a marked increase in dead cells (45.3 ± 9.9%) at 100 µM NM, compared to the controls (**Figures 1C-D**; *P* < 0.05).

To delineate the downstream metabolic alternations associated with this cytotoxic stress, we examined cellular acid-base homeostasis. NM treatment induced intracellular acidosis, as evidenced by a significant decline in intracellular pH (**Figure 1E**; *P* < 0.05). Recognizing this pH shift, we further analyzed the extracellular acidification rate (ECAR) using Seahorse metabolic flux analysis. To capture early metabolic changes without excessive cell loss, we assessed CECs exposed to a lower NM concentration (10 µM). NM-treated cells exhibited significant increase in glycolytic rate, glycolytic reserve, and glycolytic capacity (**Figures 1F-J**). Together, these findings indicate that NM exposure drives CEC metabolism towards glycolysis as an adaptive response to oxidative stress.

### NM Exposure Impairs Mitochondrial Respiration in CECs

Since mitochondrial dysfunction is a hallmark of oxidative stress-induced injury ^26,27^, we next assessed mitochondrial respiration in NM-exposed CECs. MitoSOX staining confirmed increased mitochondrial oxidative stress in NM-treated cells (**Figure 2A**). To evaluate mitochondrial function and respiration, we used the Seahorse XF Mito Stress assay to measure the OCR, a key indicator of mitochondrial respiration. OCR was recorded following sequential injections of mitochondrial stressors—oligomycin, FCCP, and antimycin A/rotenone—to calculate basal respiration, maximal respiration, spare respiratory capacity, and ATP production. After 24 hours of NM treatment, we observed a significant reduction in ATP production, basal respiration, maximal respiration, and spare respiratory capacity, while proton leak was markedly increased (**Figures 2B-H**). These findings indicate that NM exposure compromises mitochondrial function, contributing to cellular energy deficits and increased oxidative stress.

**Figure 2.**
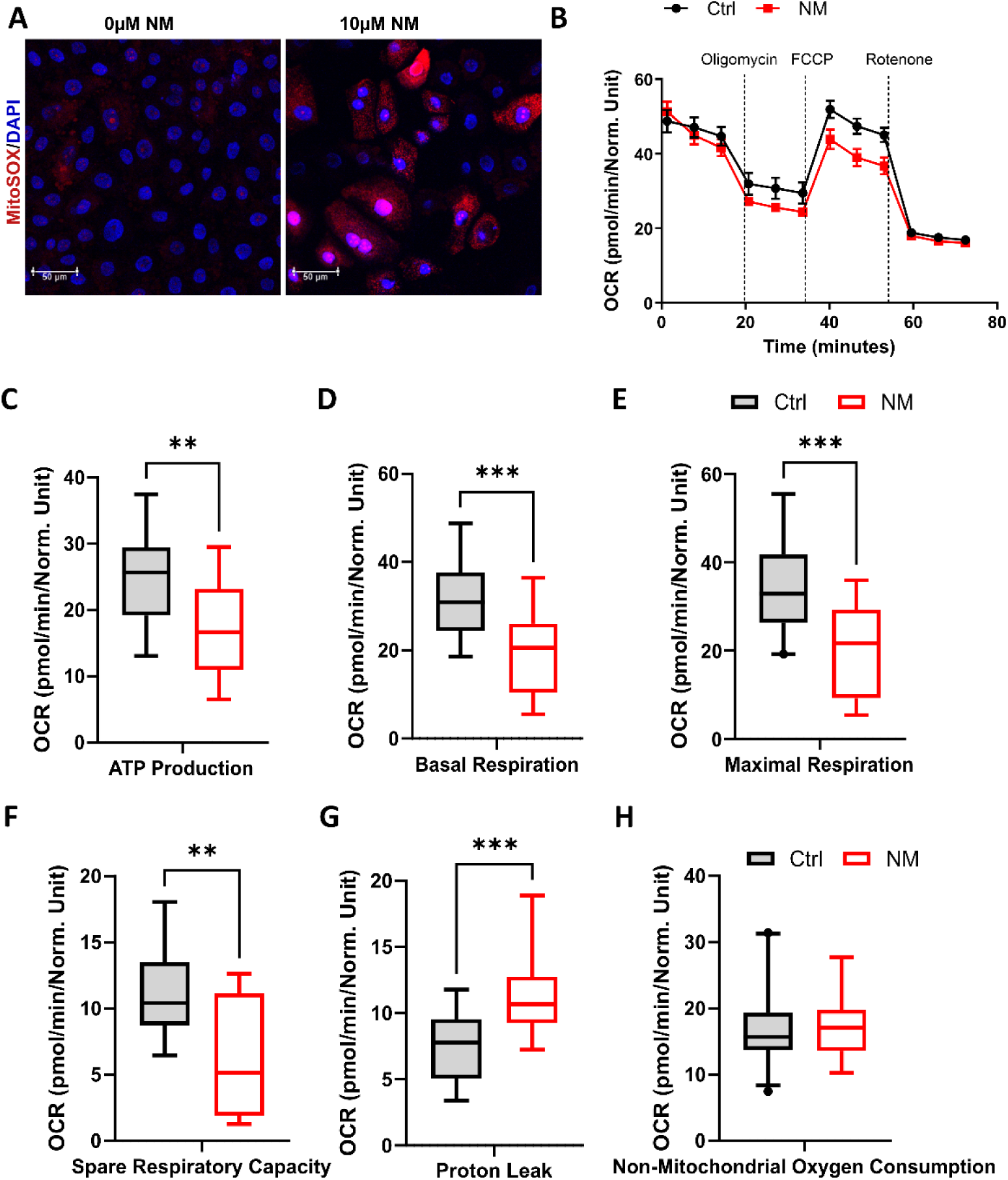
NM Exposure Impairs Mitochondrial Respiration in CECs. Corneal epithelial cells (CECs) were exposed to increasing concentrations of NM for 24 hours and mitochondrial functions were assessed. (**A**) Representative immunofluorescence images of CECs treated with 0 µM (control) or 10 µM NM using mitoSOX staining (Mitochondrial stress marker, red and nuclei are counterstained with DAPI. Scale bar = 50 µm). (**B**) Seahorse XF Mito Stress Test analysis of oxygen consumption rate (OCR) in CECs treated with NM or control. Key mitochondrial inhibitors (oligomycin, FCCP, and rotenone) were added at the indicated time points. (**C–H**) Quantification of mitochondrial respiration parameters: (**C**) ATP production, (**D**) Basal respiration, (**E**) Maximal respiration, (**F**) Spare respiratory capacity, (**G**) Proton leak, and (**H**) Non-mitochondrial oxygen consumption. NM exposure significantly reduced ATP production, basal respiration, maximal respiration, and spare respiratory capacity while increasing proton leak (n=10/group). Data are presented as mean ± SEM. Statistical significance was determined using an unpaired t-test. \*\**P* < 0.01, \*\*\**P* < 0.001

### NM Induces HIF Signaling Activation in Corneal Cells *In vitro*

Given the observed metabolic shift and hypoxia-like response, we investigated HIF signaling, a key regulator of metabolic adaptation to hypoxia. CECs, VECs and corneal fibroblasts were exposed to increasing concentrations of NM for 24 hours *in vitro*. HIF-1α and its downstream marker VEGF were analyzed by flow cytometry.

Our results demonstrated a dose-dependent increase in HIF-1α (42.2 ± 7.8% vs 4.6 ± 1.5%, *P* < 0.01) and VEGF (41.7 ± 10.5% vs 3.9 ± 1.8%, *P* < 0.05) expression in NM-treated CECs compared to untreated controls (**Figures 3A-D**). Similarly, NM exposure upregulated HIF-1α (15.6 ± 2.0% vs. 3.6 ± 1.2%, *P* < 0.01) and VEGF (28.5 ± 3.1% vs. 5.6 ± 0.2%, *P* < 0.001) expression in VECs, though to a lesser magnitude than in CECs (**Figures 3E, F**). Corneal fibroblasts also exhibited increased HIF-1α expression (11.2 ± 0.9% vs. 4.5 ± 1.1%, *P* < 0.01), but no significant induction of VEGF (**Figures 3G, H**). Notably, no significant HIF activation was observed in corneal endothelial cells (**Figure S1**). These findings indicate that NM exposure activates HIF signaling in multiple corneal cell types, particularly CECs and VECs, promoting angiogenic and stress-adaptive response.

**Figure 3.**
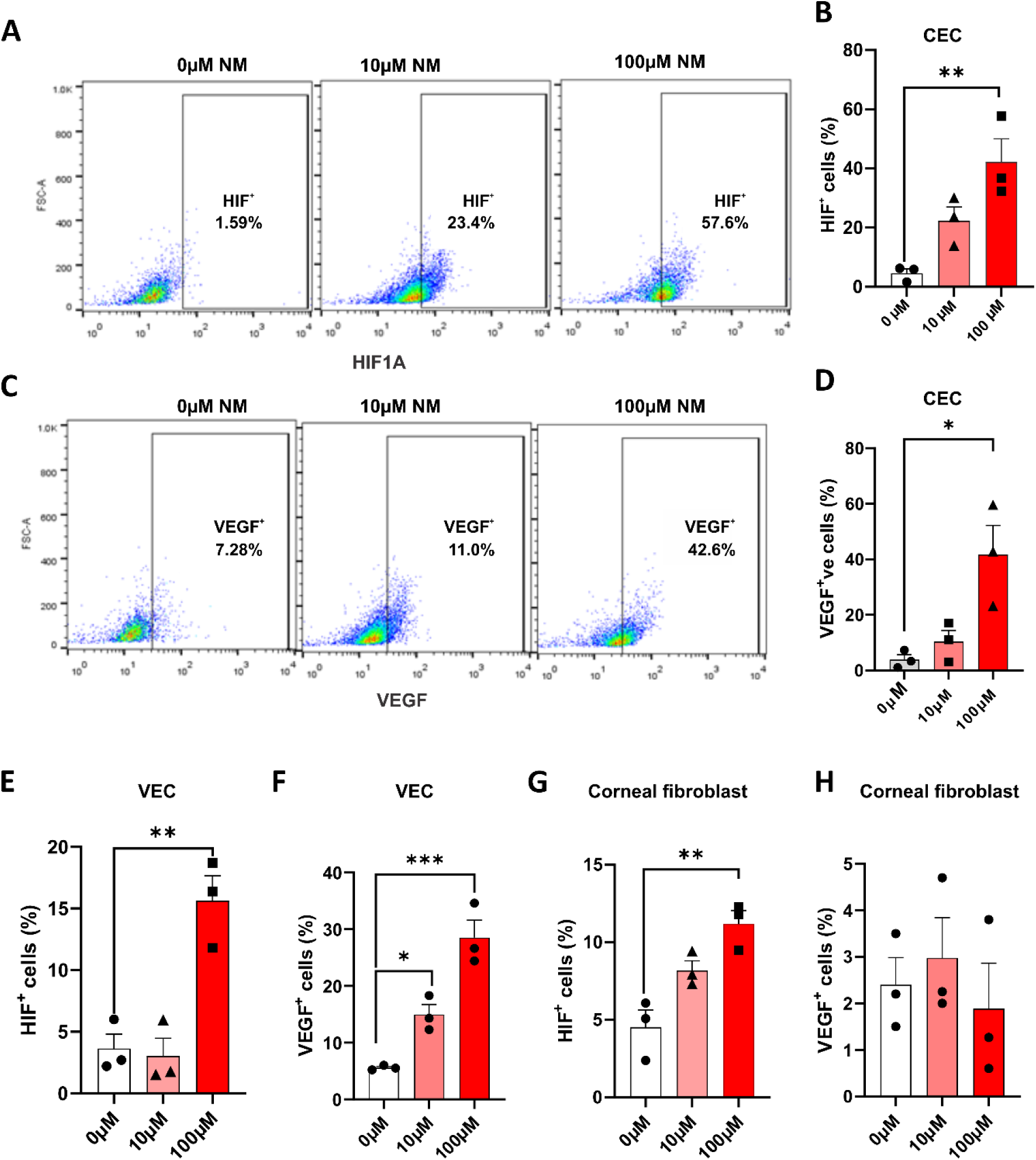
NM induces HIF signaling activation in vitro. Corneal epithelial cells (CECs), vascular endothelial cells (VECs), and corneal fibroblasts were exposed to increasing concentrations of NM, and HIF expression was assessed using flow cytometry. (**A, B**) NM exposure led to a dose-dependent increase in HIF expression in the CEC. (**C, D**) NM exposure increased VEGF expression in CEC. (**E, F**) NM exposure led to a dose-dependent increase in HIF and VEGF expression in the VEC. (**G, H**) NM exposure resulted in a dose-dependent increase in HIF expression in corneal fibroblasts, with no significant effect on VEGF expression. N = 3/group. Data are presented as mean±SEM. Statistical significance was determined using one-way ANOVA; \**P* < 0.05, \*\**P* < 0.01, \*\*\**P* < 0.001.

### Characterization of the NM Keratopathy Model

To translate our *in vitro* findings and investigate the progressive *in vivo* pathogenesis, we established a murine model of NM-induced keratopathy by topically applying 3 µL of NM (5 mg/Ml) on the cornea for 5 minutes. Slit-lamp examination revealed that corneal neovascularization emerged from day 7 post-exposure and progressively intensified, frequently accompanied by hyphema and intracorneal hemorrhage (**Figure 4A**). Neovascularization scores increased significantly starting on day 7 (1.1 ± 0.4, n = 9) and peaked at day 28 (8.6 ± 1, n = 9) (**Figure 4B**). Corneal fluorescein staining (CFS) revealed persisted epithelial barrier dysfunction, with CFS scores increasing from a baseline of 3.7 ± 0.5 pre-exposure to 12.5 ± 0.6 at day 28 (**Figure 4C, D;** *P* < 0.01). Notably, direct NM exposure did not cause an immediate corneal wound; instead, the first wound appeared later, suggesting that NM pathology may involve cellular processes leading to cell death rather than direct physical damage.

**Figure 4.**
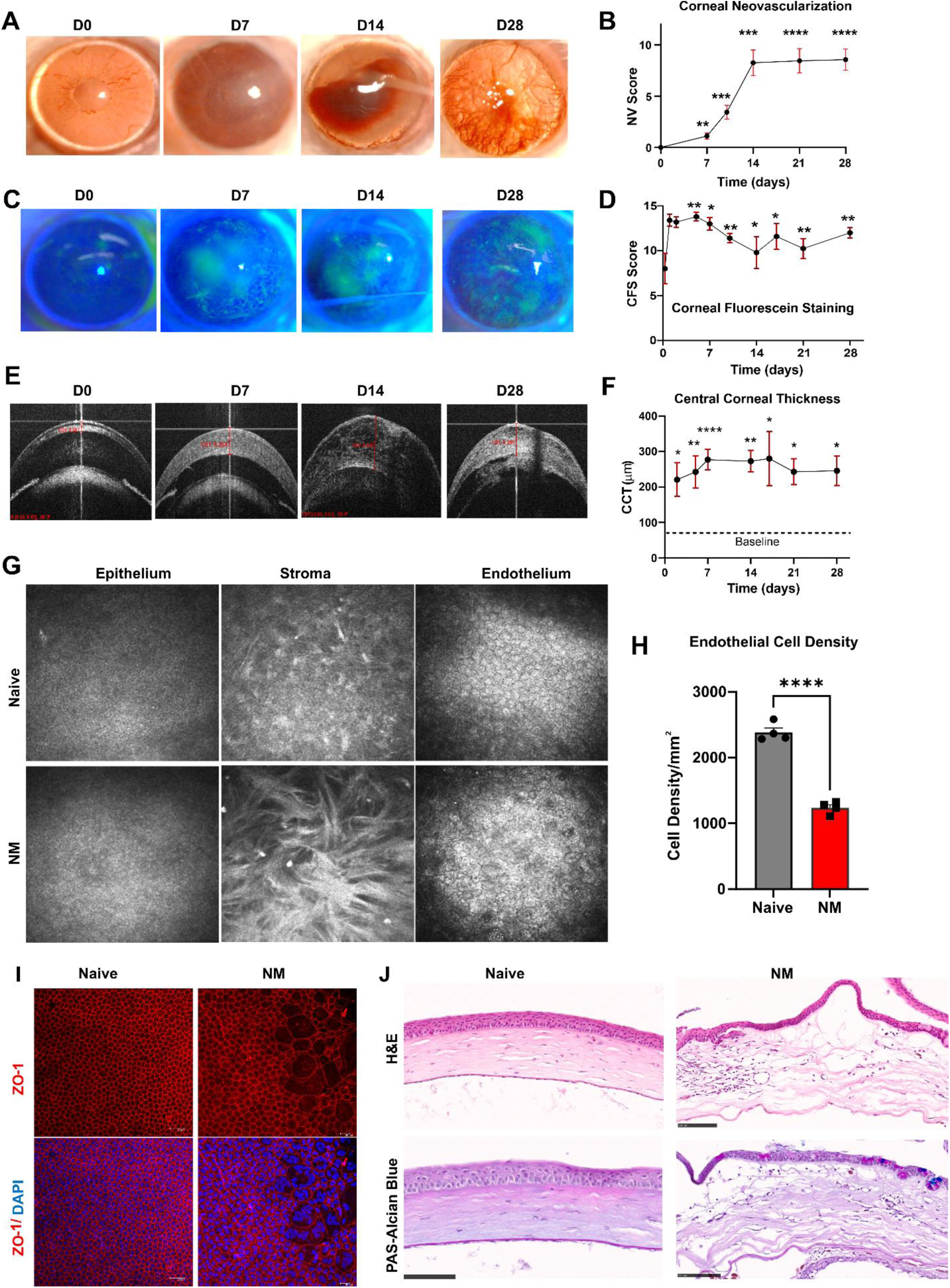
Characterization of the Nitrogen Mustard (NM) Keratopathy Model. Nitrogen Mustard (NM) injury was induced by topically applying 3 µL of 5 mg/mL NM to the cornea for 5 minutes. (**A**) Slit-lamp images demonstrate corneal opacity, neovascularization, and hyphema following exposure. (**B**) Neovascularization scores significantly increased from day 7 and continued to progress until day 28 (n = 9/group). (**C, D**) Corneal fluorescein staining (CFS) scores rose from 3.7 ± 0.5 before exposure to 12.5 ± 0.6 at day 28 post-exposure (n = 5/group). (**E**) Progressive corneal thickening was observed, with hyperfluorescence in the anterior chamber corresponding to hyphema. (**F**) AS-OCT revealed an increase in central corneal thickness (CCT) from 89.5 ± 1.1µm pre-exposure to 245.8 ± 41.2µm on day 28 post-NM exposure (n = 15/group). (**G**) In vivo, confocal microscopy (IVCM) images show cellular changes across various corneal layers in response to NM exposure. (**H**) Quantification of corneal endothelial cell density (CEnC) revealed a significant decrease in density by day 14 post-NM exposure (n = 4/group). (**I**) Immunostaining for CEnC using zonula occludens-1 (ZO-1, red) shows endothelial cell loss on day 14 post-NM exposure. (**J**) Histological examination of the cornea at day 28 post-NM exposure with hematoxylin and eosin (H&E) staining shows epithelial-stromal separation, inflammatory cell infiltration, neovascularization, and stromal disorganization. PAS-Alcian blue staining shows PAS-positive goblet cells, particularly in the limbal region. Alcian blue and PAS double-staining (blue-violet) indicates the production of acidic mucins (magnification X20). Statistical significance was determined using an unpaired t-test compared to the pre-exposure values; \**P* < 0.05, \*\**P* < 0.01 (N = 5 mice per group)

AS-OCT revealed progressive stromal edema and structural disruption, with central corneal thickness (CCT) increasing from 89.5 ± 1.1 µm at baseline to 245.8 ± 41.3 µm on day 28 (**Figure 4E, F**; *P* < 0.05). Areas of hyperfluorescence were observed in the anterior chamber, corresponding to hyphema. Additionally, there was a disruption of corneal stromal organization, suggesting fluid accumulation. IVCM on day 14 post-injury showed significant cellular changes across corneal layers, including stromal disorganization and a 48.1 ± 1.9% loss of endothelial cells, compared to the control group (**Figure 4G, H**; *P* < 0.0001). Immunostaining for ZO-1 confirmed a significant reduction in endothelial cell density post-NM exposure (**Figure 4I**).

Histological examination of the tissues on day 28 confirmed the characteristic features of the NM model. H&E staining revealed epithelial-stromal separation, inflammatory cell infiltration, and stromal edema (**Figure 4J).** Notably, PAS-Alcian blue staining identified an increase in PAS-positive goblet cells in the limbal region, indicative of mucin production and conjunctivalization of the tissue—a hallmark of NM-induced limbal stem cell deficiency ^28–30^. These findings establish NM keratopathy as a progressive disease involving significant structural and inflammatory alterations.

### NM Exposure Induces Hypoxia in Cornea and Iris

The upregulation of HIF signaling *in vitro* suggests that NM exposure may also induce a hypoxic microenvironment *in vivo*. Following ocular surface NM injury, cornea and iris tissues were collected to assess the HIF signaling using flow cytometry. We found that NM exposure induced a significant increase in HIF^+^ cell populations in the cornea at day 1 (12.4 ± 1.8%, n = 6, *P* < 0.01) and persisted till day 14 (32.4 ± 4.9%, n = 8, *P* < 0.05), compared to naïve (4.6 ± 0.8%, n = 6). Similarly, NM significantly elevated HIF^+^ cell populations in the iris at day 1 (47.1 ± 1.0%, n = 3, *P* < 0.01) and day 14 (20.5 ± 3.5%, n = 4, *P* < 0.001), compared to naïve (8 ± 0.9%, n = 4) (**Figure 5A, B**). To better understand the source of HIF expression, we sub-analyzed the HIF population based on the CD45 expression. We found that while both CD45^+^ immune cells and HIF^+^ populations increased in response to NM, the predominant HIF^+^ population in the cornea at day 1 consisted of CD45^+^ immune cells, whereas CD45^-^ resident cells became dominant by day 14 (**Figure 5C, D**). In contrast, the iris exhibited the opposite trend, with CD45^-^ cells being the primary HIF^+^ population at day 1, shifting to CD45^+^ immune cells by day 14 (**Figure 5E, F).**

**Figure 5.**
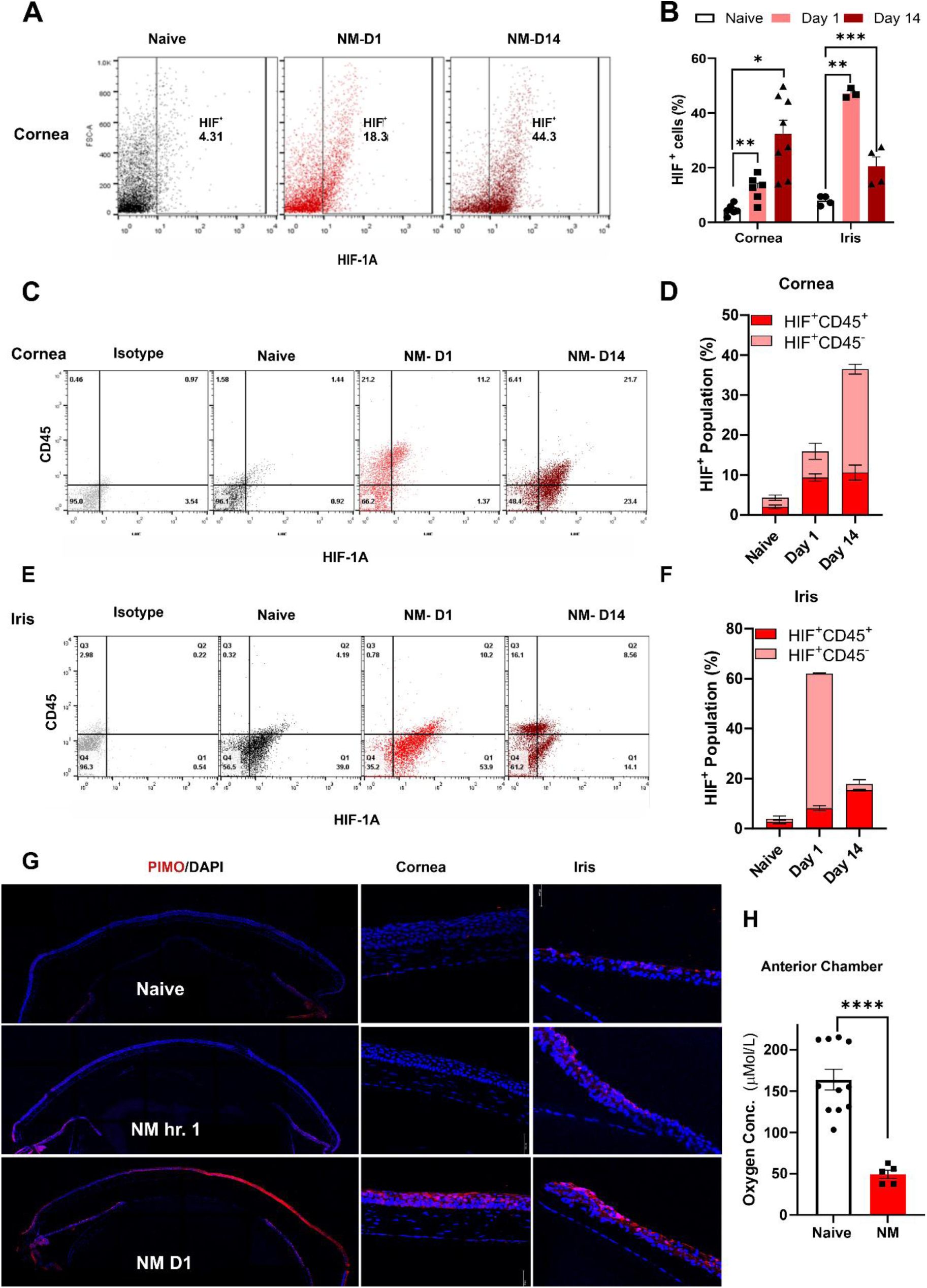
Nitrogen Mustard exposure induces hypoxia in the cornea and iris. NM ocular surface injury was induced, and corneal and iris tissues were collected at the specified time points for flow cytometry analysis. (**A**) Representative flow cytometry plots showing increased HIF expression in the cornea at days 1 and 14 post-NM exposure. (**B**) HIF^⁺^ cells significantly increased in the cornea and iris following NM treatment compared to the naïve group. (n = 8/group). (**C, D**) Analysis of the HIF^+^ cells subpopulation shows that the predominant HIF^+^ population in the cornea was CD45^+^ cells at day 1 post-exposure, whereas CD45^-^ cells became dominant by day 14 (n=5/group). (**E**) NM exposure also increases HIF^+^ and CD45^+^ cells in the iris. (**F**) In contrast to the cornea, the predominant HIF^+^ population in the iris on day 1 consisted of CD45^-^ cells, with a shift to CD45^+^ cells by day 14 (n = 5/group). (**G**) Pimonidazole hydrochloride (PIMO, red) staining, a chemical hypoxia marker, showed initial iris staining at 1 hour post-NM exposure, which became diffuse throughout the cornea and iris by 24 hours. (**H**) Real-time monitoring of oxygen levels in the anterior chamber (AC) using an oxygen sensor probe revealed a significant and immediate decline in oxygen levels following NM exposure, which persisted for up to one hour (n= 3–6/group). Data are presented as mean ± SEM. Statistical significance was determined using one-way ANOVA (**B**) and unpaired t-test (**H**); \**P* < 0.05, \*\**P* < 0.01, \*\*\**P* < 0.001, \*\*\*\**P* < 0.0001.

Tissue hypoxia was further confirmed by pimonidazole staining, which showed initial hypoxic staining in the iris at 1-hour post-exposure, progressing to diffuse staining across the cornea and iris by 24 hours (**Figure 5G**). Moreover, real-time oxygen sensor measurements in the anterior chamber revealed a significant and immediate decline in oxygen levels by 70 ± 6.2% following NM exposure, persisting for up to one hour, *P* < 0.0001 (**Figure 5H**). These findings indicate that NM exposure induces a hypoxic microenvironment *in vivo*, which may contribute to sustained HIF activation and potentially drive downstream pathological changes.

### NM Exposure Triggers an Inflammatory Response in the Cornea, Iris and Aqueous Humor

Given the observed tissue damage, we investigated the inflammatory response following NM exposure. Flow cytometry analysis revealed a significant increase in CD45^+^ immune cells infiltrating NM-exposed corneas at day 1 (14.4 ± 1.4%, n = 4, *P* < 0.05) and day 14 (9.2 ± 1.1%, n = 5, *P* < 0.001), compared to naïve controls (5.2 ± 1.5%, n = 3) (**Figure 6A, B**). Molecular analysis supported these findings, as RT-PCR demonstrated significant upregulation of the pro-inflammatory markers, including NF-κB (8.7 ± 0.6-fold, n = 3, *P* < 0.01), IL-1β (644 ± 315-fold, n = 3, *P* < 0.01), and TNF-α (18.5 ± 10.2-fold, n = 3, *P* < 0.05) in NM-treated corneas at day 14 (**Figure 6C**).

**Figure 6.**
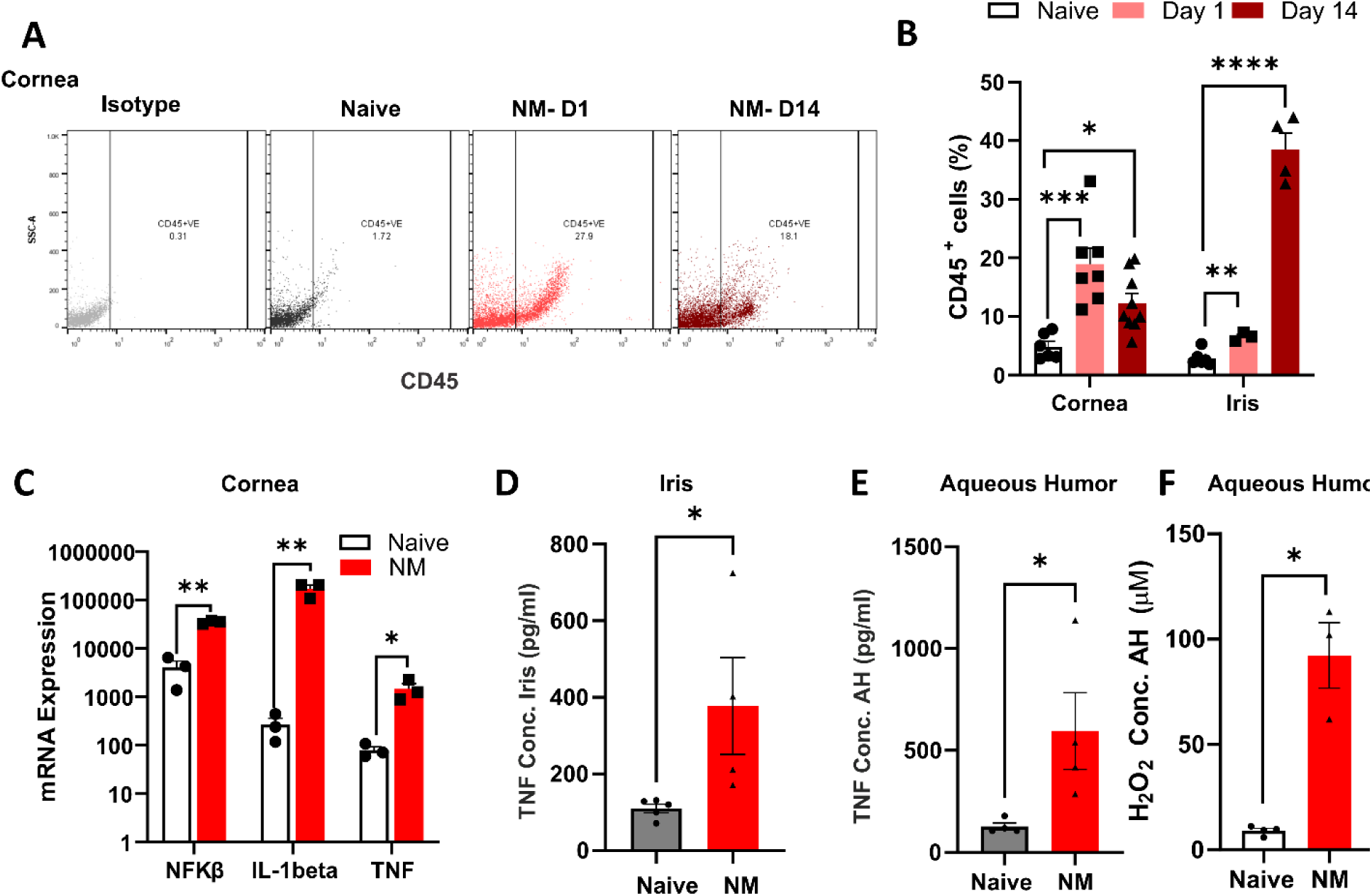
NM exposure induces inflammation in the cornea and aqueous humor. Cornea, iris and aqueous humor were collected from NM-exposed mice and analyzed for inflammatory markers and oxidative stress. (**A**) Flow cytometry plot showing CD45^+^ cells infiltration in naïve and NM-treated corneas day 1 (D1) and day 14 (D14) post-induction. Isotype control is shown for reference. (**B**) Quantification of CD45^+^ cell percentages in the cornea and iris at different time points, demonstrating increased immune cell infiltration after NM exposure (n = 8/group for cornea, n = 4/group for iris). (**C**) RT-PCR analysis of corneal tissue collected at day 14 post-injury shows upregulation of inflammatory markers NFκβ, IL-1β, and TNF mRNA expression in NM-treated corneas, compared to naïve controls (n = 4/group). **(D, E)** Iris and aqueous humor samples were collected one day after NM exposure, and TNF-α levels were measured by ELISA. NM exposure led to elevated TNF-α concentrations (pg/mL) in both the iris (**D**) and aqueous humor (**E**) at day 1 post-injury (n = 3 per group). (**F**) NM exposure resulted in an increase in H₂O₂ (µM) concentrations in the aqueous humor at day 1 post-injury, indicating increased oxidative stress levels in NM (n=3/group). Data are presented as mean ± SEM. Statistical significance was assessed using one-way ANOVA (**B**) and unpaired t-test (**D-F**); \**P* < 0.05, \*\**P* < 0.01, \*\*\*\**P* < 0.0001.

To further evaluate ocular anterior segment inflammation, iris and aqueous humor samples were collected one day post-exposure, and TNF-α levels were quantified by ELISA. NM exposure led to a significant increase in TNF-α concentrations in both the iris (377.3 ± 126.5 pg/mL vs 109.7 ± 11.2 pg/mL, n = 4, *P* < 0.05) and aqueous humor (594.6 ± 188.2 pg/mL vs 126.6 ± 17.2 pg/mL, n = 3, *P* < 0.05) compared to naïve controls (**Figures 6D, E**). Additionally, NM exposure resulted in elevated concentrations H_2_O_2_ (92.3 ± 15.5µM vs 9 ± 1.1µM, n = 3, *P* < 0.05) in the aqueous humor on day 1, compared to naïve controls, indicating an intensified inflammatory and oxidative stress response (**Figures 6F**).

To further validate the NM-induced oxidative and mitochondrial stress observed in vitro, we examined mitochondrial dysfunction markers in the cornea. RT-PCR analysis revealed a significant increase in DRP1 (2.4 ± 1.3-fold, n = 3, *P* < 0.05) on day 1 and BNIP3 (7.5 ± 1.9-fold, n = 3, *P* < 0.0001) on day 14, indicating NM-induced mitochondrial damage (**Figure S2A, B**).

### NM Exposure Induces Angiogenesis in the Cornea and Iris

Since hypoxia is a potent driver of angiogenesis, we next examined the angiogenic response following NM exposure. Cornea and iris tissues were collected on day 1 post-exposure, and flow cytometric analysis was performed to assess VEGFA expression. We found that NM significantly increased VEGF mean fluorescence intensity and VEGF^+^ cell frequency in both the cornea (22.9 ± 3.7% vs 4.6 ± 1.3%, P < 0.01) and iris (55.1 ± 4.8% vs 7.4 ± 2.3%, P < 0.001) compared to naïve controls (**Figures 7A-D**). To evaluate the functional consequence of this pro-angiogenic signal, immunofluorescence staining of whole-mount corneas confirmed extensive corneal neovascularization by day 28 (**Figure 7E**). Consistently, RT-PCR analysis revealed a significant upregulation of VEGF-A expression in both the cornea (4.9 ± 2.3-fold, *P* < 0.001) and iris (9.1 ± 2.3-fold, *P* < 0.01) (**Figures 7F-G**), indicating that NM-induced hypoxia promotes pathological ocular neovascularization.

**Figure 7.**
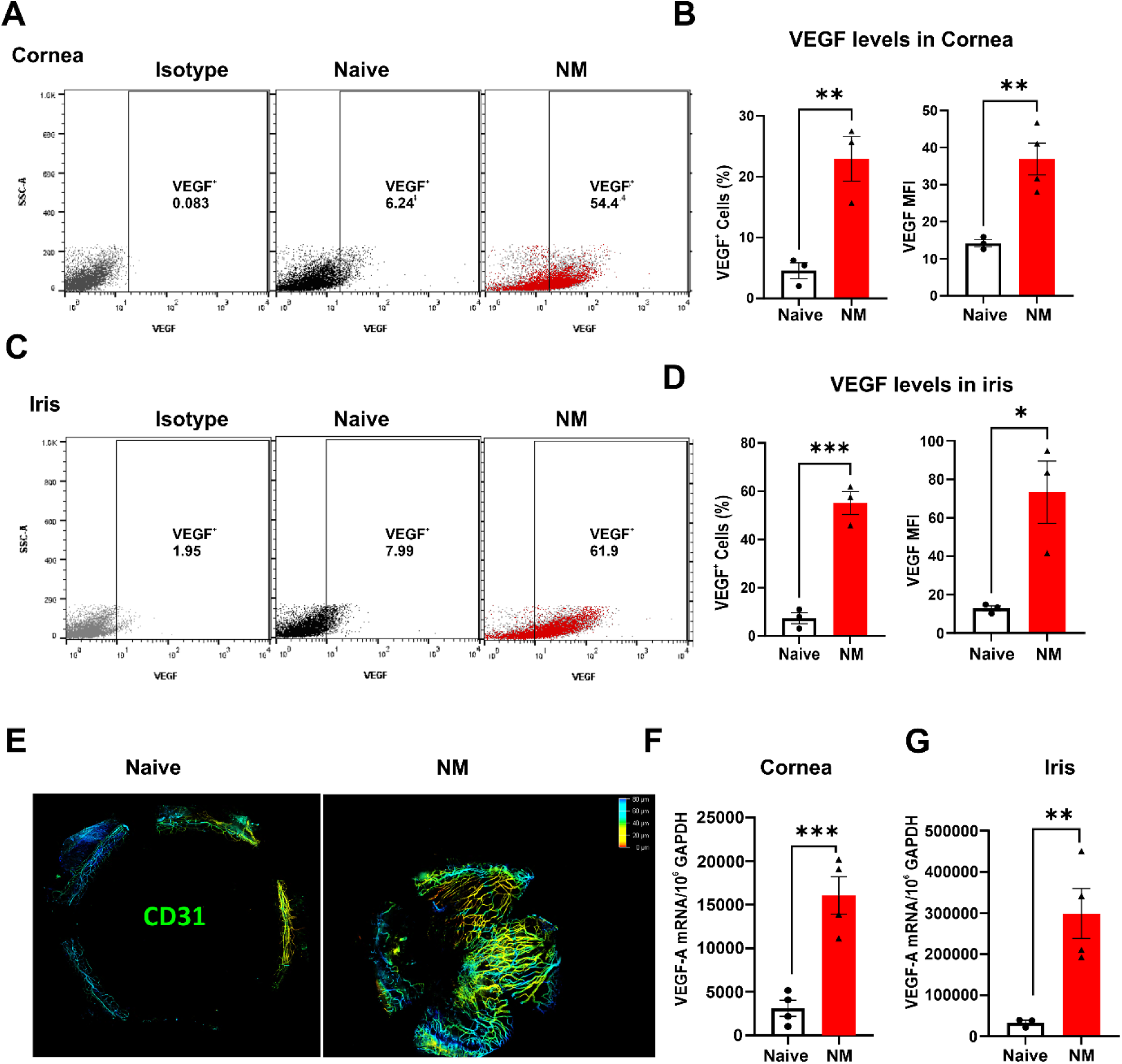
NM Exposure Induces Angiogenic Response in Cornea and Iris. (**A, B**) Flow cytometry analysis shows increased VEGF^+^ cells frequency and mean fluorescence intensity (MFI) in the cornea at day 1 post-NM exposure, compared to naive. (**C, D**) Flow cytometry analysis shows increased VEGF^+^ cells frequency and mean fluorescence intensity (MFI) in the iris at day 1 post-NM exposure, compared to naive. (**E**) Immunofluorescence staining of corneal whole mounts for CD31, a vascular endothelial marker, highlighting enhanced angiogenesis at day 28 post-NM exposure. (**F, G**) RT-PCR analysis of VEGF-A expression in the cornea (**F**) and iris (**G**) at day 28 post-exposure, confirming its upregulation following NM exposure. N= 3/group. Data are presented as mean ± SEM. Statistical significance was determined using an unpaired t-test; \**P* < 0.05, \*\**P* < 0.01, \*\*\**P* < 0.001.

### SSOE Treatment Attenuates NM-Induced Ocular Pathology

To investigate potential therapeutic strategies, we assessed the effects of SSOE treatment on NM-induced ocular injury. SSOE-treated eyes exhibited a significant reduction in corneal neovascularization clinical scores (5.9 ± 0.9 vs 8.6 ± 1, *P* < 0.05) and lower hyphema severity grades (1.3 ± 0.5 vs 2 ± 0.5, *P* < 0.05) compared to untreated NM-exposed eyes (**Figures 8A-C**). AS-OCT analysis revealed preserved corneal structure and a significant reduction in CCT (168.3 ± 32.4 µm vs 326.4 ± 83.7 µm, *P* < 0.05) in SSOE-treated corneas compared to untreated NM group (**Figures 8D, E**). Histological analysis demonstrated a significant decrease in goblet cell counts (10.7 ± 4.7 vs 42 ± 18 cells / cornea, *P* < 0.01) in SSOE-treated eyes, indicating mitigation of cornea conjunctivalization (**Figure 8G**). Additionally, RT-PCR analysis confirmed a significant reduction in VEGF-A expression by 64.4 ± 7.6% in the cornea (**Figure 8I**, *P* < 0.001) and 67.9 ± 4% in the iris (**Figure 8J**, *P* < 0.05) Consistently, TNF-α expression was markedly suppressed by 89.7 ± 2% in the cornea (**Figure 8K**, *P* < 0.05) and 66.1 ± 26.1% in the iris (**Figure 8L**, *P* < 0.01), further supporting the anti-inflammatory and anti-angiogenic effects of SSOE.

**Figure 8.**
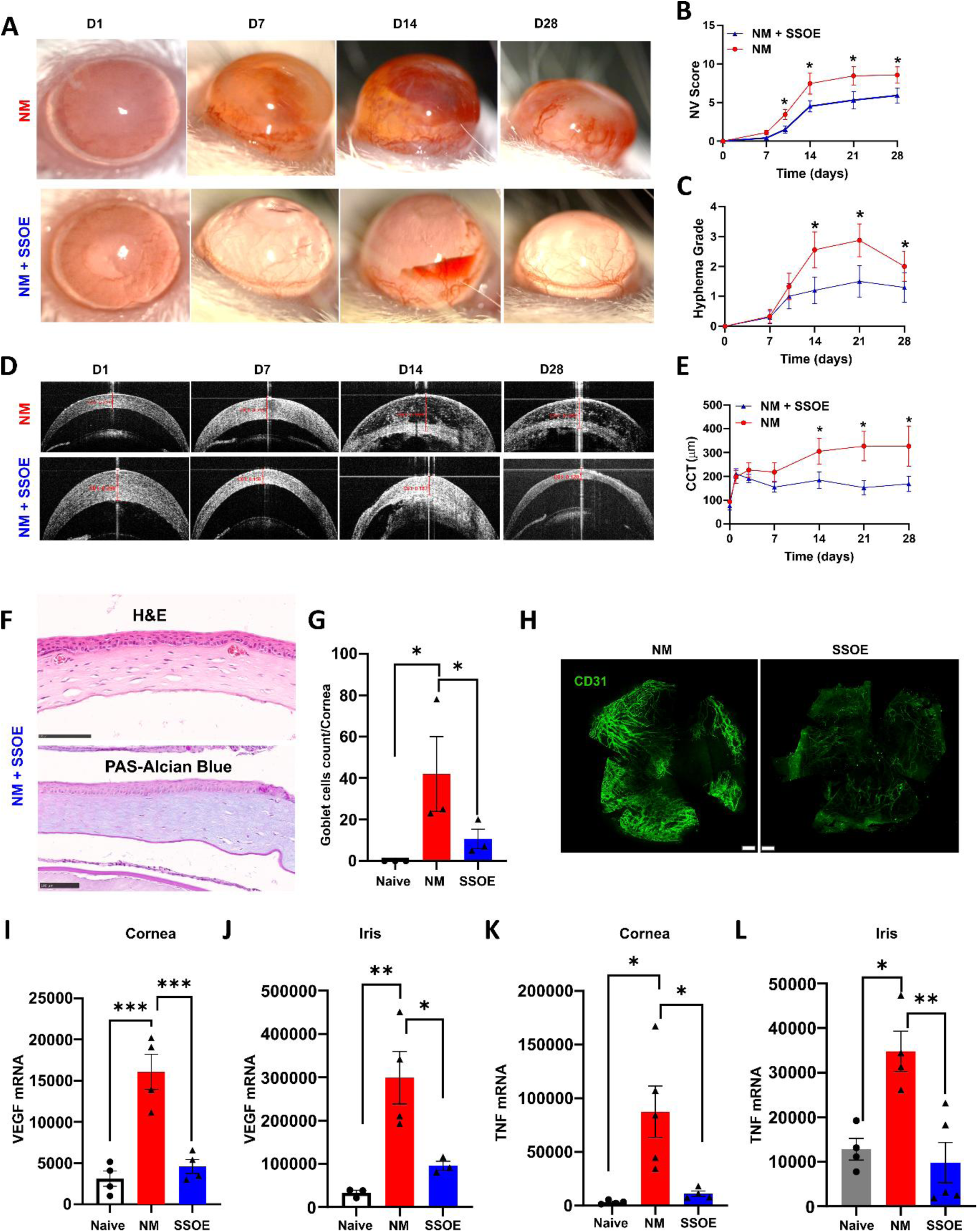
SSOE treatment mitigates ocular inflammation, and neovascularization, induced by NM exposure. NM injury was induced, followed by topical application of either PBS or SSOE for 14 days post-exposure. (**A**) Representative slit-lamp images of NM and NM + SSOE-treated eyes showing reduced corneal neovascularization, and hyphema in the SSOE-treated group. (**B**) Quantification of neovascularization (NV) scores over time, indicating a significant reduction in the SSOE-treated group from day 7 onwards compared to untreated (n = 9/group). (**C**) Grading of hyphema severity over time, showing lower hyphema grade in SSOE-treated eyes from day 14 onwards (n = 9/group). (**D**) AS-OCT images demonstrate preserved corneal structure in the SSOE-treated group compared to untreated. (**E**) Central corneal thickness (CCT) measurements over time show a significant decrease with SSOE treatment from day 14 onwards (n = 9/group). (**F**) Hematoxylin and eosin (H&E) and periodic acid–Schiff (PAS)-Alcian blue staining of corneal sections show reduced stromal edema, and inflammatory infiltrate with preserved limbus in the SSOE-treated corneas. (**G**) Quantification of goblet cell counts per cornea, showing a significant decrease in the NM induced-conjunctivalization with SSOE treatment, as evidenced by the goblet cell numbers/cornea (n = 3/group). (**H**) CD31 immunostaining (green) of whole-mount corneas shows reduced neovascularization in the SSOE-treated group (Scale bar = 300 µm). (**I–J)** RT-PCR analysis shows a reduction in VEGF-A mRNA expression in the cornea (**I**) and iris (**J**) in the treated group (n = 3/group). (**K–L**) RT-PCR analysis shows a reduction in TNF mRNA expression in the cornea (**K**) and iris (**L**) in the SSOE-treated group (n = 3/group). Statistical significance was determined using an unpaired t-test (**B, C, E**) and one-way ANOVA (**I-L**); Data are presented as mean ± SEM, with statistical significance denoted as \**P* < 0.05, \*\**P* < 0.01, \*\*\**P* < 0.001.

### SSOE Treatment Reduces Cell Death, Hypoxia, and Inflammation

Building on these findings, we next examined whether SSOE treatment also alleviates NM-induced cellular stress, tissue hypoxia and inflammatory responses. Cornea and iris tissues were collected from SSOE-treated eyes on day 14 post-exposure, and flow cytometry analysis was conducted. In the cornea, SSOE treatment significantly reduced cell death (10.8 ± 1.8% vs 18.4 ± 1%, *P* < 0.01) (**Figures 9A, B**), HIF^+^ cells population (6.5 ± 3.6% vs 11.8 ± 1.5%, *P* < 0.05) (**Figures 9D, E**), and CD45 cell infiltration (3.9 ± 2.7% vs 9.2 ± 1.1%, *P* < 0.05) (**Figures 9G, H**) compared to untreated NM controls. Similarly, in the iris, SSOE-treated group exhibited decreases in cell death (8.4 ± 1.9% vs 21.2 ± 4.8%, *P* < 0.05) (**Figure 9C, S3**), HIF^+^ cells population (29.9 ± 1.5% vs 34.5 ± 1.1%, *P* < 0.001) (**Figures 9E, F, S3**), and CD45 cell infiltration (21.3 ± 0.9% vs 44.5 ± 6.4%, *P* < 0.05) (**Figure 9I, S3**).

**Figure 9.**
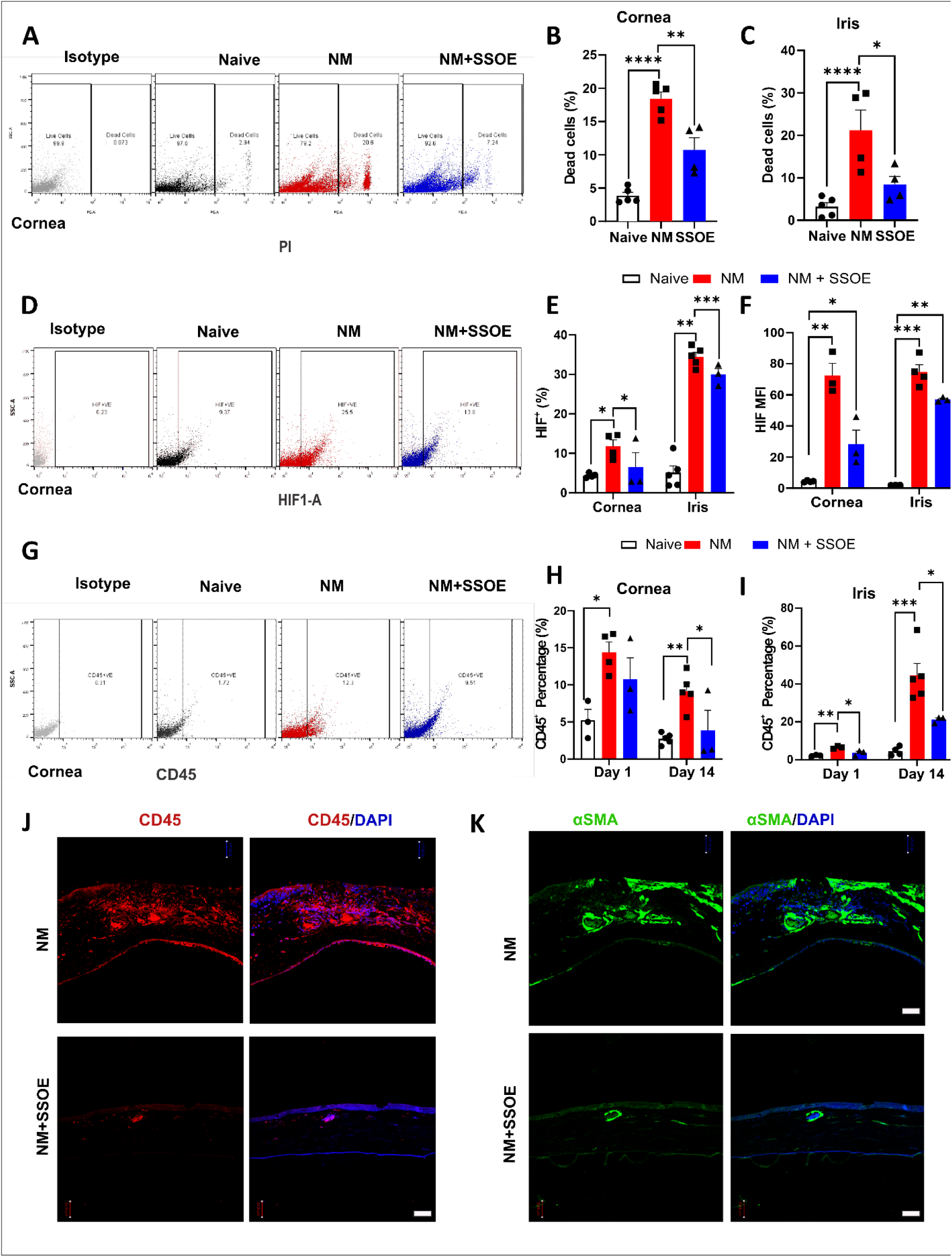
SSOE treatment reduces cell death, hypoxia, and inflammation induced by NM exposure. (**A, B**) Flow cytometry analysis of viability staining (propidium iodide) of cornea collected at day 14 post-injury, showing increased cell death in NM and attenuation with SSOE treatment. (**C**) Quantification of dead cell percentages in the iris, demonstrating a significant reduction with SSOE treatment. (**D**) Flow cytometry plots of HIF-1^+^ expression in cornea collected 14 days post-NM exposure, indicating increased hypoxia in NM and its partial reversal with SSOE treatment. (**E, F**) Flow cytometry analysis shows reduced HIF-1^+^ cell frequency and mean fluorescence intensity (MFI) with SSOE treatment in the cornea and iris at day 14 post-NM exposure. (**G**) Flow cytometry plots of CD45 expression in cornea on day 14 post-NM injury, illustrating increased inflammation in NM and reduced infiltration with SSOE. (**H, I**) Quantification of CD45 immune cell percentages in cornea and iris at days 1 and 14, demonstrating a significant decrease in inflammatory cell infiltration with SSOE treatment at day 14 post-exposure (n = 3-5/group). (**J**) Immunofluorescence staining of CD45 (red) and DAPI nuclear counterstaining (blue) showing suppressed immune cell infiltration in SSOE-treated corneas at day 28 post-injury (Scale bar = 50 µm). (**K**) Immunofluorescence staining of SMA (green) and DAPI nuclear counterstaining (blue) showing suppressed fibrosis in SSOE-treated corneas day 28 post-injury (Scale bar =50 µm). Data are presented as mean ± SEM. Statistical significance was determined using one-way ANOVA; \**P* < 0.05, \*\**P* < 0.01, \*\*\**P* < 0.001, \*\*\*\**P* < 0.0001.

To further characterize the long-term impact of SSOE on immune infiltration and fibrosis, we performed a histological examination of corneal cross-sections on day 28. Consistent with our previous findings, SSOE-treated corneas exhibited substantially reduced leukocyte infiltration (**Figure 9J**). Moreover, SSOE-treated corneas showed lower expression of α-SMA, a marker of myofibroblast activation and fibrosis (**Figure 9K**), suggesting that SSOE mitigates NM-induced fibrotic remodeling. Collectively, these results highlight the therapeutic potential of SSOE in reducing both structural and cellular damage caused by NM exposure.

## Discussion

Mustard agents are highly potent, lipophilic compounds that rapidly penetrate cellular membranes, causing apoptosis and significant tissue damage ^31^. Ocular exposure to these agents can lead to irreversible vision loss, making the development of a clinically relevant mustard keratopathy model essential for advancing therapeutic strategies ^32^. In this study, we characterize a NM-induced ocular surface injury model, highlighting the molecular pathways driving disease progression, particularly the role of HIF signaling and angiogenesis (**Figure 10**). Additionally, we demonstrate that SSOE treatment alleviates NM-induced ocular damage, offering a promising therapeutic approach.

**Figure 10.**
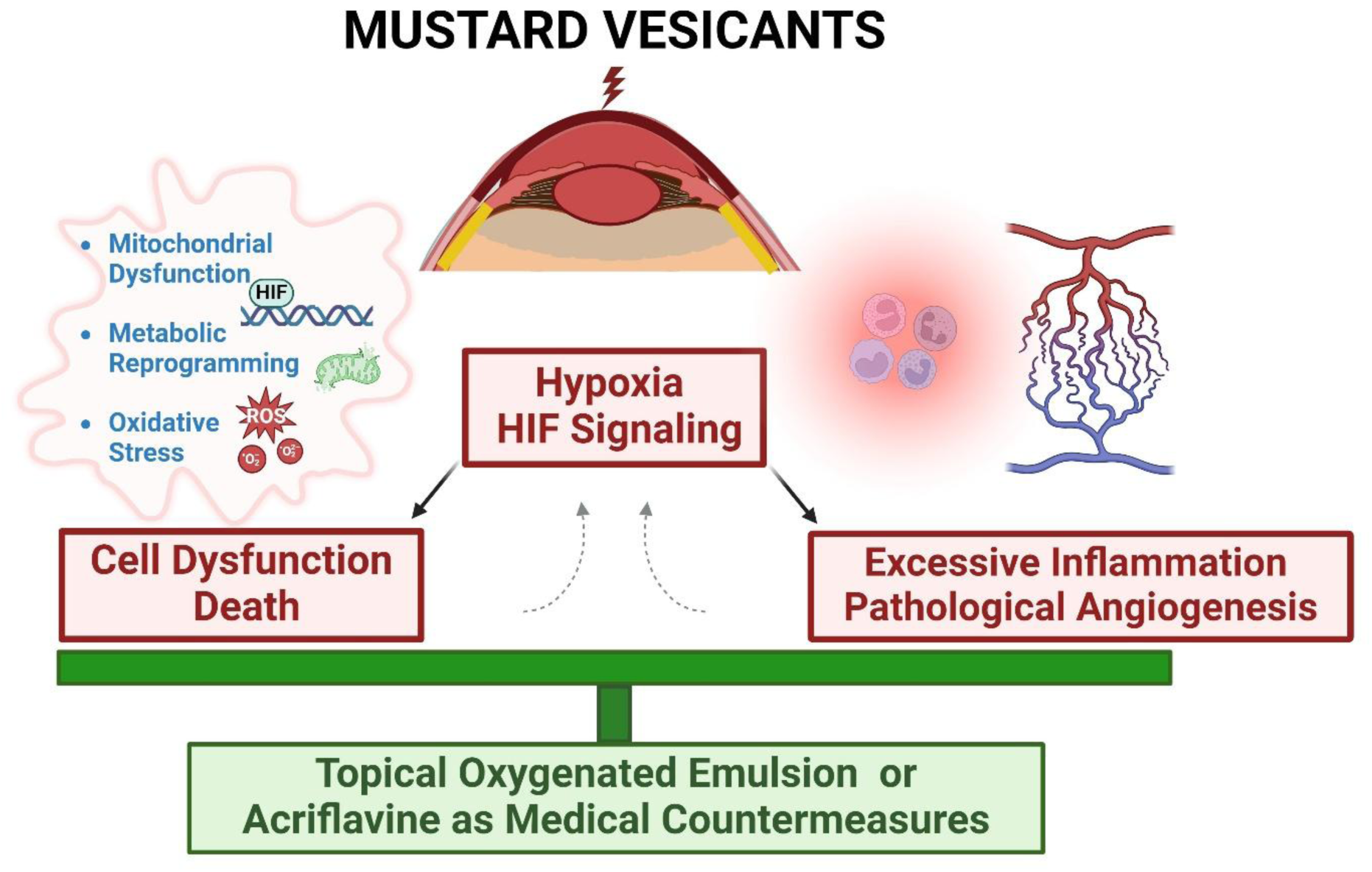
NM Induces Metabolic Reprogramming, Hypoxia, and Neovascularization in Cornea. Graphical abstract showing that NM exposure triggers metabolic reprogramming, HIF activation, and pathological neovascularization, sustaining tissue damage and SSOE mitigates NM-induced corneal pathology by reducing inflammation, hypoxia, and neovascularization. The figure was created with BioRender.com

Mustard keratopathy inflicts a wide range of ocular injuries, with the most severe cases involving limbal stem cell deficiency, corneal neovascularization and perforation ^30,33^. To elucidate the underlying cellular mechanism, we first established an *in vitro* model and subsequently validated our findings *in vivo*. Specifically, we analyzed mitochondrial function and metabolic changes in CECs. NM exposure increased nitrotyrosine expression, indicating peroxynitrite formation—a reactive nitrogen species known to impair mitochondrial function and drive inflammation ^34,35^. Additionally, NM induced a metabolic shift toward glycolysis, evidenced by increased extracellular acidification rate (ECAR) and glycolytic reserve, resembling the “Warburg effect” observed in inflamed and hypoxic tissues ^36^. This glycolytic reprogramming aligns with prior reports showing increased glucose uptake during corneal wound healing under stress conditions^37^. Besides the metabolic shift, NM exposure led to mitochondrial dysfunction with decreased ATP production, basal respiration, and maximal respiratory capacity, alongside increased proton leak—indicative of bioenergetic inefficiency (**Figure 2**). These findings highlight the role of mitochondrial stress in NM-induced corneal injury, as mitochondrial impairment and reactive oxygen species (ROS) generation are known to promote apoptosis and impair wound healing ^38^. It is worth mentioning that we also found NM-induced BNIP3 and DDRP1 expressions which are markers of mitochondrial dysfunction and mitophagy *in vivo* ^18,39^, confirming the mitochondrial dysfunction in NM corneal injury.

Since metabolic shifts and mitochondrial dysfunction are closely regulated by HIF signaling^11,12,40^, we explored its role in NM pathology. NM exposure induced HIF-1α activation in both *in vitro* and *in vivo* models, suggesting hypoxia plays a key role in disease progression. NM-treated CECs showed a dose-dependent increase in HIF expression and VEGF secretion *in vitro* (**Figure 3**). Flow cytometry revealed a significant increase in HIF^+^ and VEGF^+^ cells in the cornea and iris, with a dynamic shift in immune cell populations over time. Upregulated VEGF-A expression further supports hypoxia-driven angiogenesis. Notably, we observed a rapid decline in oxygen levels in the anterior chamber following NM exposure. Pimonidazole staining confirmed early hypoxia in the iris a 1-hour post-exposure, later extending to the cornea (**Figure 5**). These findings suggest that NM-induced oxygen depletion results from increased metabolic demand and vascular dysfunction. Consistent with our observations, Jampol et al. previously reported iris ischemia and protein leakage into the aqueous humor following NM exposure, further supporting the link between NM-induced hypoxia and ocular vascular dysfunction ^41^. Corneal hypoxia has been implicated in various pathological conditions, including chemical and mechanical injury ^19,42^, highlighting the need to target hypoxia-driven pathways early in disease progression.

To validate our *in vitro* findings in a physiological context, establishing a reliable *in vivo* model of mustard keratopathy is essential. However, the extent of injury depends on NM concentration and exposure duration ^43^. While previous studies have explored different NM doses and application methods, not all successfully replicate key pathological features such as epithelial-stromal separation and corneal edema ^32,44^. Systemic toxicity further limits dose escalation and the handling requirements of sulfur mustard complicate model development ^45^. In our study, topical application of 25 mM NM for 5 minutes successfully induced an acute ocular injury model without systemic toxicity. This approach resulted in epithelial barrier disruption as evidenced by corneal fluorescein staining, corneal neovascularization, edema, endothelial cell loss, limbal stem cell deficiency, and epithelial-stromal separation—closely mirroring human mustard keratopathy (**Figure 4**). Interestingly, we also observed hyphema and intracorneal hemorrhage, previously reported in rabbits ^46,47^ but rarely in humans. This discrepancy may be attributed to the smaller anterior chamber in mice, allowing NM to penetrate the iris and trigger inflammation. However, uveitis and anterior chamber involvement have been reported in human mustard keratopathy ^48,49^, suggesting an extension of NM pathology beyond the cornea.

A key finding of our study is the central role of inflammation in NM-induced corneal pathology (**Figure 6**). We observed significant CD45^+^ immune cell infiltration and upregulation of proinflammatory cytokines (IL-1β, TNF-α, and NF-κB), consistent with previous reports demonstrating NM-triggered inflammatory cascades in ocular and dermal models ^50–52^. Elevated TNF-α levels in the aqueous humor indicate pan-ocular inflammation extending beyond the corneal epithelium to the iris, which was further supported by increased CD45 and TNF-α expression in the iris. TNF-α is a key mediator of corneal inflammation, contributing to leukocyte recruitment and epithelial barrier disruption ^53–55^. Moreover, increased H₂O₂ in the aqueous humor suggests oxidative stress, further exacerbating inflammation and cellular injury ^56–58^. The rise in TNF-α and H₂O₂ may result not only from inflammatory cell infiltration but also from the disruption of the blood-aqueous barrier ^41,59,60^. Notably, we observed a decrease in corneal endothelial cell density correlating with corneal edema. The elevated inflammatory and oxidative markers on day 1-post exposure in the aqueous humor likely contributed to this endothelial toxicity^61^.

Given the central role of HIF signaling, we investigated the therapeutic potential of SSOE, an inhibitor of HIF activation. SSOE treatment significantly reduced HIF^+^ cell expression in the cornea and iris, mitigating NM-induced hypoxia (**Figure 9**). Clinically, SSOE decreased corneal neovascularization, hyphema severity, and inflammatory cell infiltration (**Figure 8**). Furthermore, it reduced VEGF-A and TNF-α expression, indicating suppression of both angiogenic and inflammatory pathways. SSOE also preserved corneal epithelial integrity and reduced conjunctivalization, further supporting its protective effects. By alleviating oxidative stress and inflammation, SSOE aligns with prior studies demonstrating the therapeutic potential of oxygen supplementation in reversing corneal pathology. The observed reduction in CD45^+^ immune cell infiltration and HIF expression suggests that SSOE counteracts hypoxia-driven damage, offering a multi-targeted therapeutic strategy.

While our study provides new insights into NM-induced corneal pathology, several limitations should be acknowledged. Our model primarily focuses on acute injury, and long-term studies are needed to assess chronic effects. Additionally, while SSOE demonstrated therapeutic efficacy, further research is required to elucidate its precise mechanism of action, particularly its effects on mitochondrial function and metabolic pathways. Although we emphasize hypoxia-induced HIF activation, other pathways, such as NF-κB activation, may also contribute and warrant further investigation. Moreover, combining SSOE with existing anti-inflammatory therapies could enhance protection against NM-induced corneal injury. Finally, the potential barrier effects of the treatment vehicle itself cannot be ruled out.

In conclusion, our study elucidates the mechanisms underlying NM-induced corneal injury, highlighting the interplay between inflammation, oxidative stress, hypoxia, and angiogenesis. We demonstrate that NM exposure triggers metabolic reprogramming, HIF activation, and pathological neovascularization, sustaining tissue damage. Importantly, we identify SSOE as a promising therapeutic agent that mitigates NM-induced corneal pathology by reducing inflammation, hypoxia, and neovascularization. These findings provide a foundation for future investigations into targeted therapies for NM-induced ocular injury and other chemically induced corneal diseases.

## Acknowledgment

This work was supported by the NIH R21EY034833 (JY) and the NIH/NEI core grant P30 EY003790. The views expressed are solely those of the authors and do not reflect the official policy or position of the National Institutes of Health or the US Government.

## Notes

### Competing Interest Statement

The authors have declared no competing interest.

