## Supplemental Figure 1, 2, 3 for "Mitigating Mustard Vesicant-Induced Corneal Injury via Topical Oxygen Emulsion: Targeting Hypoxia, Mitochondrial Dysfunction and Inflammation"

### Supplementary Figures

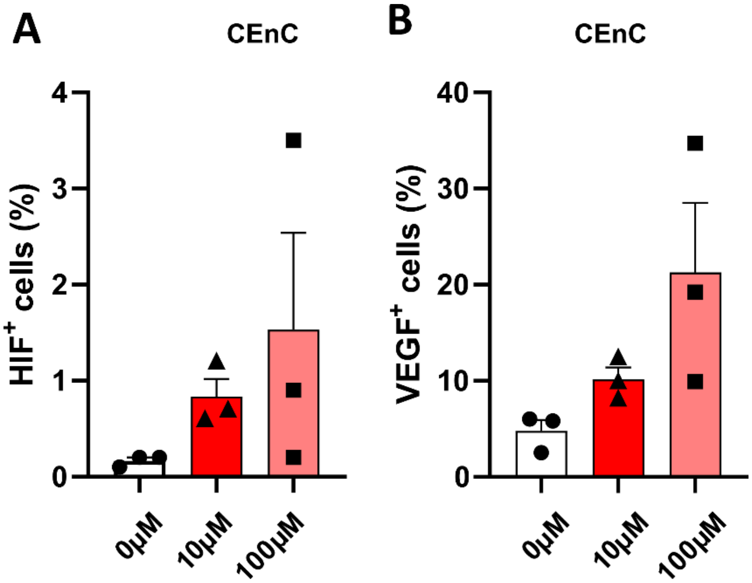


**Figure S1. Effect of NM Exposure on Corneal Endothelial Cells (CEnC)**
No significant increase in the expression of HIF or VEGF was observed in CEnC in response to NM exposure. Data are presented as mean ± SEM. Statistical significance was determined using a one-way ANOVA test.

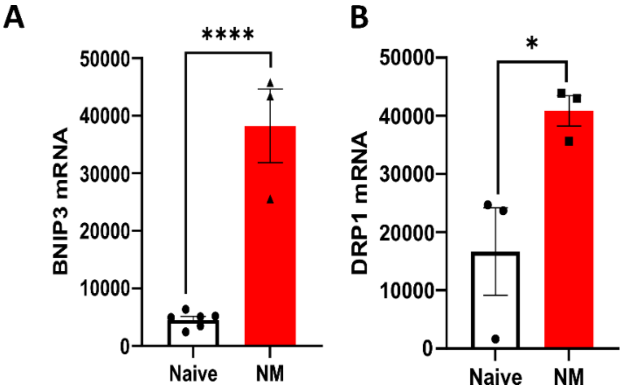


**Figure S2. NM exposure induces mitochondrial damage in the cornea.**
RT-PCR analysis shows significant upregulation of the mitochondrial markers BNIP3(**A**) and DRP1 (**B**) mRNA expression in the cornea, compared to naïve. Data are presented as mean ± SEM. Statistical significance was determined using an unpaired t-test; $*P < 0.05$, $****P < 0.0001$.

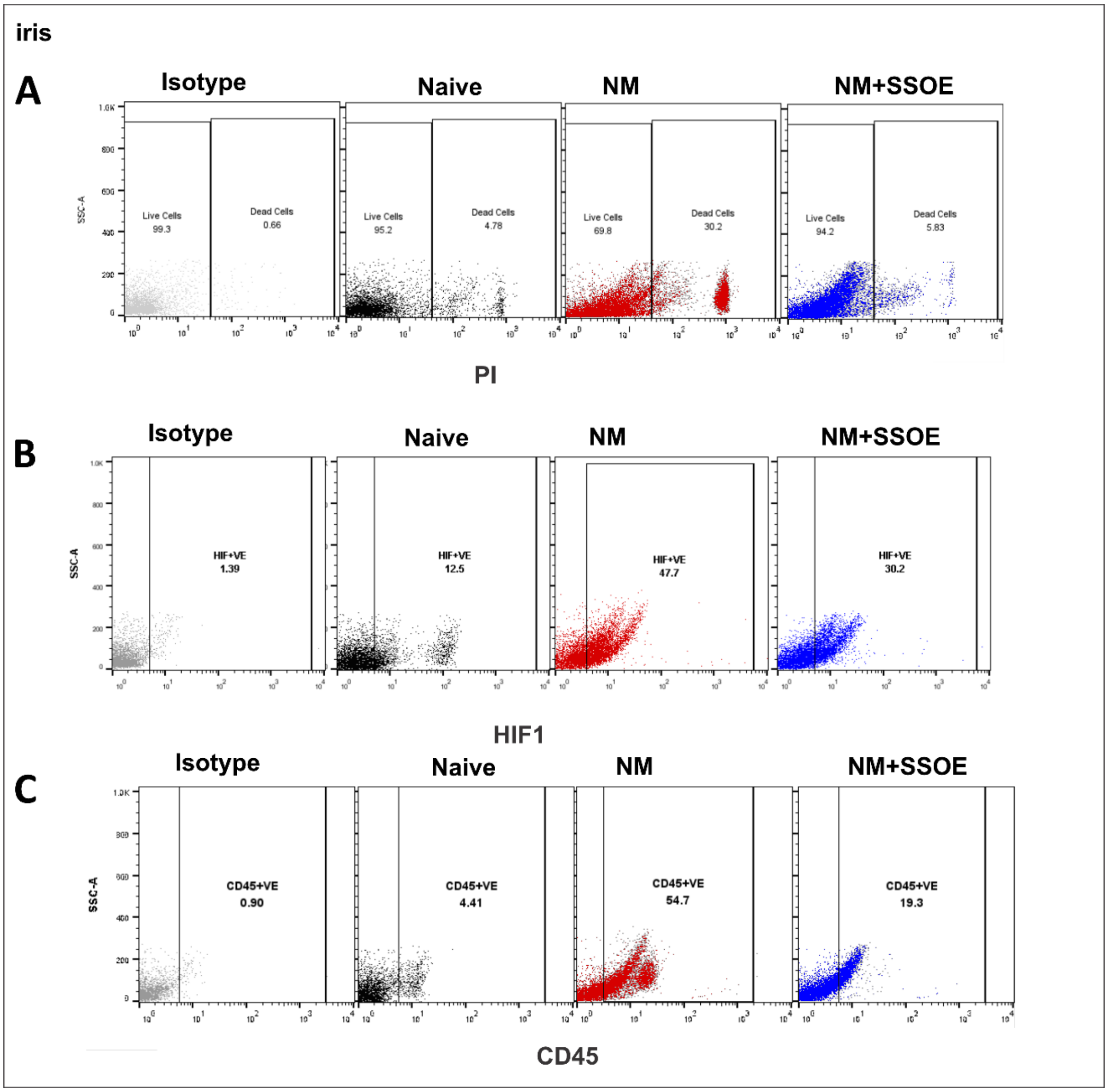


**Figure S3. SSOE treatment reduces cell death, hypoxia, and inflammation induced by NM exposure in the iris.** (**A**) Flow cytometry analysis of viability staining (propidium iodide) of iris collected at day 14 post-injury, showing increased cell death in NM and attenuation with SSOE (**B**) Flow cytometry plots of HIF-1 expression in iris indicating increased hypoxia in NM and its partial reversal with SSOE treatment. (**C**) Flow cytometry plots of CD45 expression in iris immune cells, illustrating increased inflammation in NM and reduced infiltration with SSOE.
